# Closing the exon-edge gap: disease-specific variant interpretation for NF1 that flags missed splicing defects for RNA testing

**DOI:** 10.64898/2026.12.08.772101

**Authors:** Prabhumallikarjun Patil

## Abstract

**Background:** Rare-disease variants are interpreted with genome-wide predictors and gene-specific ClinGen expert-panel rules. In NF1, many disease-causing variants act on splicing. We tested both against NF1’s own RNA, laboratory, population and clinical data.

**Methods:** We built an open NF1 interpretation pipeline and tested splicing predictors (SpliceAI, Pangolin, MaxEntScan, AlphaGenome), missense predictors (AlphaMissense, REVEL) and protein stability and structure (ThermoMPNN, FoldX) against published RNA and minigene results, laboratory function assays, gnomAD and ClinVar, including variants of uncertain significance followed from January 2022 to November 2026. Scores were mapped to the ClinGen NF1 evidence codes (secondary analysis). Primary rules were fixed before testing, later analyses are labelled, and the pipeline was re-run independently.

**Results:** On unseen ClinVar variants, Pangolin at exon edges with SpliceAI elsewhere caught 95 of 96 pathogenic splicing variants against 83 for SpliceAI, with 30 against 16 false alarms among 2,992 benign variants. In two RNA-tested sets and the ClinVar set, the panel’s splicing rule gave no pathogenic code to 10 of 37, 23 of 44 (4 unscorable) and 17 of 89 (8 not codable) exon-edge defects; Pangolin flagged 10, 19 and 17 of these. Pangolin flagged 34 of 348 exon-edge variants seen in two or more gnomAD individuals, against 7 for SpliceAI, but only 2 of 98 seen ten or more times (post hoc); flags of every rule concentrated in the rarest variants. For missense variants, REVEL had a higher area under the curve than AlphaMissense on laboratory truth (0.885 against 0.811; n = 68), and adding stability and structure failed its pre-set pass mark. Of 3,012 NF1 single-nucleotide variants of uncertain significance in January 2022, 95% were unresolved in November 2026. Among 125 later resolved, today’s panel codes pointed the wrong way once, and Pangolin flagged all 5 later-pathogenic exon-edge variants that lacked a splicing code.

**Conclusions:** The ClinGen NF1 codes are a sound base but under-call splicing defects at exon edges. A second splicing predictor there works best as a trigger for RNA testing rather than as evidence, and protein stability and structure as context. Gene-specific truth, rules fixed in advance and independent re-runs may transfer to other genes.

## Background

Neurofibromatosis type 1 is caused by loss of function of NF1, a gene of 57 constitutive exons in which a high proportion of disease-causing variants are non-coding or splicing variants [1], many of them outside the two canonical letters at each exon boundary.

Laboratories classify variants with the ACMG/AMP framework [2]. For NF1, the ClinGen Neurofibromatosis and Schwannomatosis expert panel has now specified gene-specific rules (CSpec GN109 v1.0, released 19 November 2026) [3], including SpliceAI [4] and REVEL [5] cut-offs for computational evidence. Whether those cut-offs suit this gene’s splicing architecture has not been tested against NF1 RNA data.

We asked five questions. First, which splicing predictor, or combination, best separates NF1 variants that change splicing from those that do not, judged by RNA rather than by database labels? Second, what does a more sensitive rule cost in false alarms, judged by RNA-normal variants and by variants seen in the general population? Third, how do the panel’s own splicing and missense codes perform on the same truth? Fourth, do protein stability and structure add to sequence-based missense predictors? Fifth, would today’s codes have pointed the right way for real NF1 VUS that were later resolved? Primary analyses used rules fixed in writing before their test data were seen, and the pipeline was re-run independently.

## Methods

### Pre-specified plans

Each analysis had a written plan stating the rule, its comparators, the truth source, exclusions and a pass mark, saved before the test data were pulled (Figure 1). Later changes were logged with date and reason. Rules noticed after seeing results were labelled post hoc and tested again on new data; analyses added after results were seen are labelled post hoc and descriptive. Plans were saved with dates in the project repository, not lodged in a public registry. Two analyses were exploratory: the first comparison of splicing predictors on the answer keys, and the protein layers on the 68 laboratory variants, which had been examined before.

**Figure 1.**
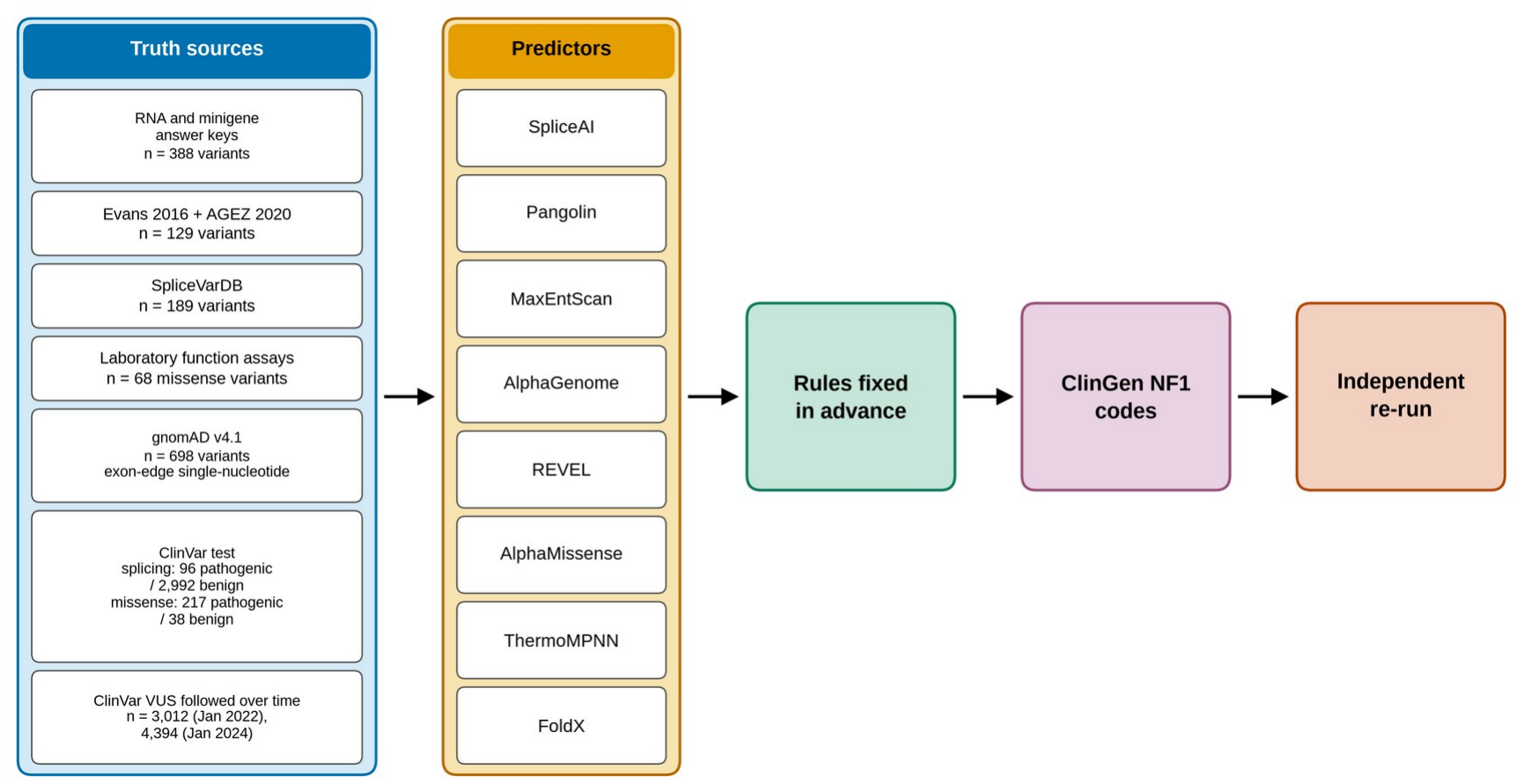
Study design from truth sources to independent re-run. Six kinds of truth (left) were used to test eight predictors (middle). Primary rules and pass marks were written down before the test data were pulled. Scores were then mapped to the ClinGen NF1 expert-panel evidence codes (CSpec GN109 v1.0), and the pipeline was re-run independently. Counts are the number of variants from each source; sources overlap, so no total is given.

### Truth sources

(1) RNA and minigene results from published NF1 studies, copied cell by cell from the source tables: Morbidoni et al. 2021 (minigene) [6], Valero et al. 2011 (patient RNA) [7], Ha et al. 2021 (patient RNA) [8], Douben et al. 2023 (exon trap and RNA) [9], Evans et al. 2016 (blood RNA, Tables 3 and 4) [10] and the AG-exclusion-zone study of 91 intronic acceptor-site variants (supplementary Table S1) [11]. (2) SpliceVarDB [12], NF1 entries with an experimental splicing result (189 variants; downloaded 6 December 2026; CC BY-NC). (3) Laboratory function assays for 68 missense variants from Thomas et al. 2012 [13], Long et al. 2022 [14] and Douben et al. 2023 [9] (47 with lost function, 21 with function kept). (4) ClinVar [15] pathogenic and benign variants, retrieved through Ensembl [16]. (5) gnomAD v4.1 [17] NF1 variants (exomes and genomes) as population stand-in negatives. (6) ClinVar variant summary files of January 2022, January 2024 and 30 November 2026, for the follow-up of VUS.

### Exclusions

Any variant used to build or choose a rule was excluded from every later test, matched by genomic position and by name. Variants in the ClinVar test, where the two-of-three rule was first noticed, were kept only in secondary RNA analyses. Duplicates across sources were counted once. The exception is the gnomAD analysis, reported as its plan was written: it includes three answer-key variants; excluding them gives 14 and 345 variants and lowers each false-alarm count by at most one.

### Position classes

Variants were classed as canonical (the two intronic letters at each exon boundary), exon edge (Ensembl’s splice-region terms: three exonic letters, intron +3 to +8, and −3 to −17), deep intronic, or inside an exon. Genome positions were computed from the classic 57-exon transcript (NM_000267.3), checked against Ensembl for 4,645 variants with no mismatch. Classing from genome position alone agreed with the name-based route for 142 of 142 RNA-tested single-letter changes. Every reference base was checked against GRCh38. Variant names follow NM_000267.3, as the ClinGen NF1 panel does; the MANE transcript (NM_001042492.3) adds 63 bases after c.4110.

### Splicing predictors

SpliceAI 1.3 [4] and Pangolin [18] were run directly on GRCh38 chromosome 17 (50-base window, without masking), so insertions and deletions could be scored; the Pangolin score is the larger of the maximum gain and the maximum loss.

MaxEntScan [19] scored native-site windows; AlphaGenome 2 [20, 21] scored splice sites on a 1 Mb interval. Research thresholds: SpliceAI 0.5, Pangolin 0.2, MaxEntScan a 15% fall in native-site strength, AlphaGenome 0.5 (0.2 secondary).

### Rules compared

SpliceAI 0.5 alone (the tool’s original rule); the region rule (Pangolin 0.2 at exon edges, SpliceAI elsewhere); and two of three (at exon edges, at least two of SpliceAI, Pangolin and MaxEntScan agree; SpliceAI elsewhere; SpliceAI alone when fewer than two can score). Canonical variants are called changed by every rule and were not tested.

### ClinGen evidence codes

The panel’s rules were copied verbatim from CSpec GN109 v1.0. Splicing PP3: SpliceAI gain and loss both at least 0.4, or any one score at least 0.6; splicing BP4: no SpliceAI score of 0.18 or more; in between, no code. Missense PP3: REVEL v1.3 at least 0.641; BP4: at most 0.248. PP3 is not combined with PVS1, and canonical variants take PVS1. The ClinGen splicing subgroup’s cut-offs (Walker et al. 2023 [22]; PP3 at 0.2, BP4 at 0.1 or below) were a sensitivity arm. AlphaMissense bands from the ClinGen calibration of computational tools (Pejaver et al. 2022 [23]; Bergquist et al. 2025 [24]) were research context only. Pangolin, MaxEntScan, AlphaGenome, ThermoMPNN and FoldX carry no code; Pangolin at 0.2 at exon edges was treated as a flag for RNA testing. For the tool, Pangolin was precomputed with the same settings for all 4,536 possible single-nucleotide changes at NF1 exon edges; its scores matched the study’s for all 784 variants scored in both. These codes were applied to existing scores as a dated secondary analysis.

### Exon-edge false alarms

gnomAD exon-edge single-letter changes passing quality filters and not classified pathogenic in ClinVar formed two tiers: allele frequency of 1 in 10,000 or more (primary; five times the panel’s maximum credible allele frequency of 0.00002) and allele count of 2 or more (secondary). SpliceVarDB variants recorded as normal or splice-altering formed a laboratory arm. Two post hoc, descriptive analyses followed: RNA-normal exon-edge variants pooled across all RNA sources, and the share of variants flagged across gnomAD allele-count groups including singletons.

### Follow-up of VUS

NF1 single-letter changes classed as VUS in the January 2022 (primary) and January 2024 (secondary) ClinVar files were matched by VariationID to the November 2026 file. Outcome: later pathogenic or likely pathogenic, later benign or likely benign, or unresolved. The panel direction was PP3 if any splicing or missense code was PP3, BP4 only if every applicable code was BP4, and no code otherwise.

### Protein predictors

AlphaMissense [25]; REVEL [5]; ThermoMPNN [26] on the full resolved neurofibromin chain from cryo-EM structure 7PGR [27] (2,423 residues, 48,460 substitutions); FoldX [28] stability on the repaired chain (one run in the pre-specified analysis, then repeated with three runs per variant as a check, mean reported); FoldX binding energy on the RAS (6OB2) [29] and SPRED1 (6V65) [30] complexes (three runs); and structural landmarks (buried, RAS interface, SPRED1 interface, lipid-binding module). The pre-specified series rule required AlphaMissense of at least 0.564 and one supporting signal (ThermoMPNN ≥ 1.0, FoldX ≥ 1.6 kcal/mol, or a landmark).

### Statistics

Exact binomial 95% intervals; exact McNemar tests on paired calls; area under the ROC curve for continuous scores; Cochran-Armitage test for trend across ordered allele-count groups. No correction was made for multiple comparisons.

### Reproducibility

A second AI agent (Grok) re-ran the pipeline from a written protocol in a separate run on the author’s workstation, and repeated the gnomAD and SpliceVarDB analyses with its own code. Outputs were compared value by value, and every discrepancy was traced and logged. FoldX binding energies were not independently reproduced, because the re-run log ended before the complex runs finished.

### Use of large language models

Pipeline code, analyses and draft text were produced with Claude (Anthropic; Opus 5.5) working under the author’s direction. A second model, Grok (xAI), ran the independent re-analyses on the author’s workstation. Every number in this paper was computed by code and checked against saved results files; source tables were copied from the papers, never typed from memory; and no language model assigned a variant class. The author designed the study, set the rules and reviewed every analysis and sentence.

## Results

### Splicing predictors on the answer keys

On the held-out answer-key set (103 variants that change splicing, 212 that do not), SpliceAI at 0.5 caught 93 and passed 207; Pangolin at 0.2 caught 99 and passed 194; AlphaGenome at 0.5 caught 88 and passed 209. The region rule, chosen on an earlier set, caught 97 and passed 207 (McNemar against SpliceAI 4 against 0, p = 0.125). Splicing effects of variants inside exons were often missed: of 11 such changes, SpliceAI caught 5, Pangolin 7 (with 16 false alarms among 195 normal exonic variants) and AlphaGenome 3.

### Unseen ClinVar test

Among 96 pathogenic and 2,992 benign variants not used before, SpliceAI caught 83 with 16 false alarms; the region rule caught 95 with 30 false alarms (a rise of 0.47 percentage points), meeting its pre-set criterion. Over all variants the two rules disagreed 26 times, the region rule right 12 times and SpliceAI 14 times (exact McNemar p = 0.85): the gain is concentrated in pathogenic exon-edge variants, the cost spread over benign ones. AlphaGenome caught 73 with 4 false alarms. At exon edges alone, Pangolin caught 89 of 89 with 19 false alarms among 575 benign variants; requiring two of three to agree caught 88 of 89 with 7 false alarms. That last rule was noticed here, so it was tested again on RNA truth.

### Two of three on fresh RNA-confirmed variants

Combining Evans 2016 and the AG-exclusion-zone study, the primary set held 58 RNA-confirmed changes (44 at exon edges, 13 deep intronic, 1 inside an exon) and 12 RNA-normal variants. SpliceAI caught 36 of 53 scorable changes, two of three 42 of 53 (6 against 0 discordant, p = 0.031), and the region rule 50 of 55. All rules passed all 12 normal variants. Against the region rule, two of three was wrong seven times where the region rule was right and never the reverse (p = 0.016). Adding variants also in the ClinVar test gave the same picture (SpliceAI 82 of 103, two of three 92 of 103, region rule 100 of 105). SpliceAI and MaxEntScan could not score some deletion-insertions, most of which Pangolin could.

### ClinGen NF1 panel codes on RNA truth

At the panel’s cut-offs, many RNA-confirmed splicing defects received no pathogenic code, and a few received the benign one (secondary analysis; non-canonical variants; Table 1).

**Table 1.**
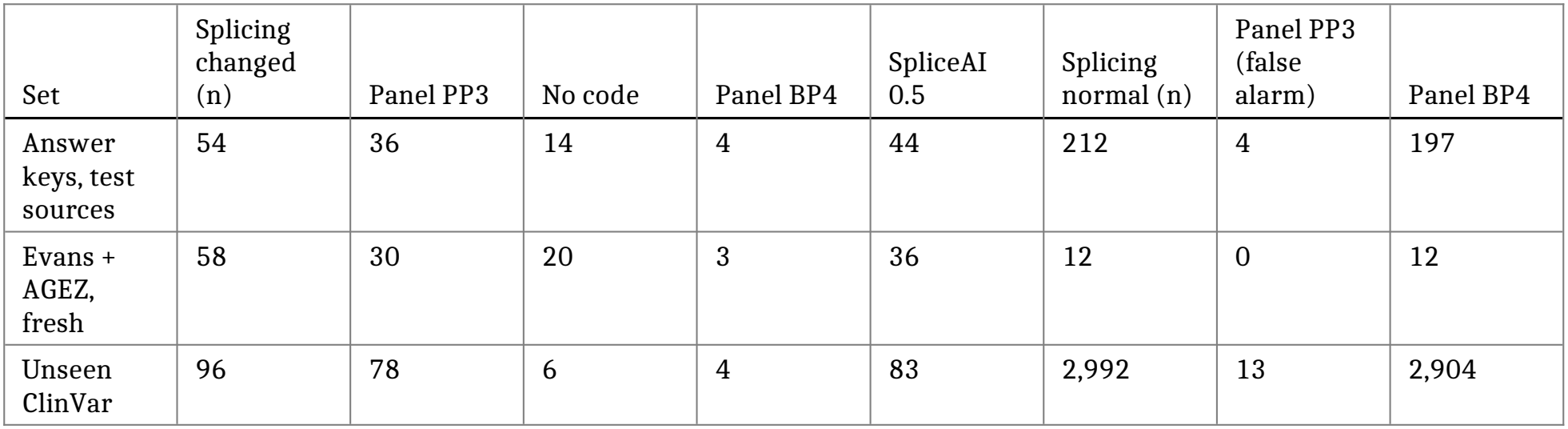
ClinGen NF1 panel splicing codes for non-canonical variants with known splicing outcome.

| Set | Splicing changed (n) | Panel PP3 | No code | Panel BP4 | SpliceAI 0.5 | Splicing normal (n) | Panel PP3 (false alarm) | Panel BP4 |
|---|---|---|---|---|---|---|---|---|
| Answer keys, test sources | 54 | 36 | 14 | 4 | 44 | 212 | 4 | 197 |
| Evans + AGEZ, fresh | 58 | 30 | 20 | 3 | 36 | 12 | 0 | 12 |
| Unseen ClinVar | 96 | 78 | 6 | 4 | 83 | 2,992 | 13 | 2,904 |

Five Evans and AGEZ deletion-insertions had no SpliceAI score. In the ClinVar set only the maximum SpliceAI score was stored, so 8 pathogenic and 9 benign variants with a maximum of 0.4 to 0.6 could not be coded. At exon edges (Figure 2), the panel rule left 10 of 37, 23 of 44 (4 without a SpliceAI score) and 17 of 89 (8 not codable from the stored score) defects without PP3; Pangolin flagged 10, 19 and 17 of them. Defects given BP4 numbered 4 of 54, 3 of 58 and 4 of 96; Pangolin flagged 0, 1 and 3 of these. In SpliceVarDB (all 84 scorable exon-edge splice-altering variants, descriptive), the panel rule caught 59 against 66 for SpliceAI 0.5, missing 7 that SpliceAI caught and catching none that it missed (exact p = 0.016). The splicing subgroup’s 0.2 cut-off caught more (50 of 54, 50 of 58, 91 of 96) at more false alarms (15 of 212; 72 of 2,992).

**Figure 2.**
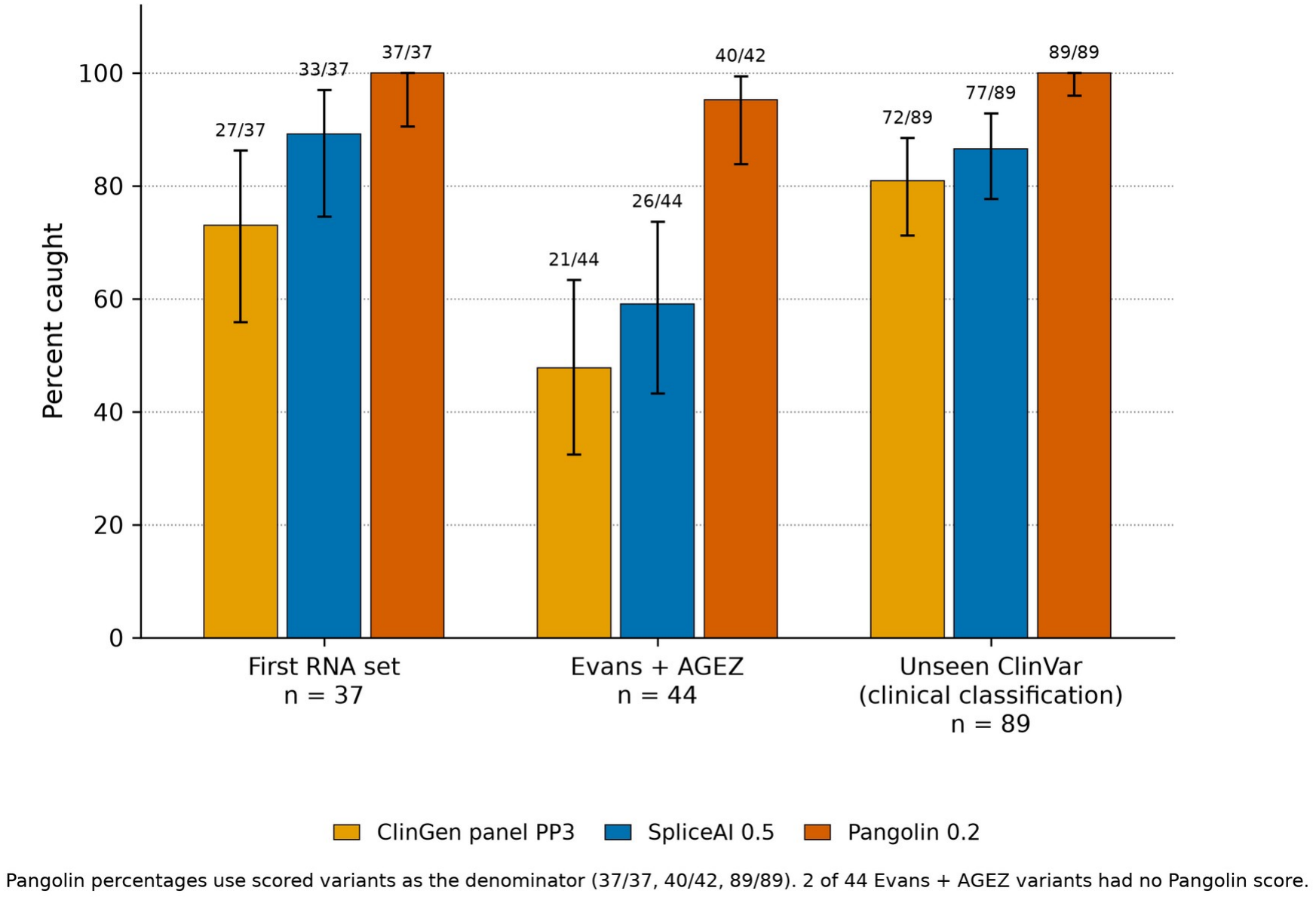
Exon-edge splicing defects caught by the ClinGen panel rule, SpliceAI and Pangolin. Percentage of exon-edge splicing defects given a pathogenic splicing signal by the ClinGen NF1 panel’s PP3 rule (SpliceAI gain and loss both at least 0.4, or any score at least 0.6), SpliceAI at 0.5 and Pangolin at 0.2. Sets: the first RNA answer-key test sources (n = 37); RNA-confirmed variants from Evans et al. 2016 and the AG-exclusion-zone study not used before (n = 44); and unseen ClinVar pathogenic variants (n = 89; clinical classification, not RNA). Whiskers are exact 95% binomial intervals; labels give caught over all variants in the set for the panel rule and SpliceAI (4 Evans and AGEZ variants had no SpliceAI score and count as not caught) and caught over scored for Pangolin (2 Evans and AGEZ variants had no Pangolin score). The ClinVar set stored only the maximum SpliceAI score, so 8 variants with a maximum of 0.4 to 0.6 could not be coded by the panel rule and are counted as not caught. Canonical variants are excluded.

### False alarms at exon edges

In gnomAD, no rule flagged any of the 15 exon-edge variants with allele frequency of 1 in 10,000 or more. Among 348 seen in two or more individuals, SpliceAI 0.5 and the panel rule flagged 7, two of three 21 and Pangolin 34 (exact McNemar against SpliceAI p < 0.0001). One flagged variant, c.6085G>T, is an RNA-proven splicing defect present in two gnomAD individuals, so these counts are upper bounds. SpliceVarDB held no exon-edge variant with a normal result that had not already been used. Pooling every RNA-normal exon-edge variant across sources (post hoc) gave 12; every rule flagged the same 2 (both frameshift deletions, c.3708del and c.4361_4367del), so Pangolin added no false alarm. In the same pool, Pangolin caught 135 of 138 RNA-abnormal exon-edge variants, two of three 126 of 136, SpliceAI 0.5 109 of 136 and the panel rule 95 of 136.

Without the first set, in which the Pangolin threshold was chosen, these were 128 of 131, 119 of 129, 106 of 129 and 92 of 129, with 2 of 10 false alarms for every rule.

### Flags concentrate in the rarest variants (post hoc)

Across all 698 eligible gnomAD exon-edge single-letter changes, singletons included, every rule flagged rare variants far more often than common ones (Figure 3, Table 2; Cochran-Armitage trend, all p < 0.01). Among variants seen 10 or more times, Pangolin flagged 2 of 98 (2%; 95% interval 0.2 to 7.2%), the closest available estimate of its false-alarm rate; the excess among rarer variants is consistent with some flags being real splicing defects kept rare by selection.

**Table 2.** gnomAD exon-edge variants flagged by each rule, by allele count.

| Allele count in gnomAD | Variants | SpliceAI 0.5 | Panel PP3 | Two of three | Pangolin 0.2 |
|---|---|---|---|---|---|
| 1 | 350 | 24 (6.9%) | 20 (5.7%) | 46 (13.1%) | 61 (17.4%) |
| 2 | 90 | 3 (3.3%) | 3 (3.3%) | 7 (7.8%) | 11 (12.2%) |
| 3–9 | 160 | 4 (2.5%) | 4 (2.5%) | 12 (7.5%) | 21 (13.1%) |
| 10 or more | 98 | 0 | 0 | 2 (2.0%) | 2 (2.0%) |
| Trend p |  | 0.001 | 0.005 | 0.0006 | 0.0004 |

**Figure 3.**
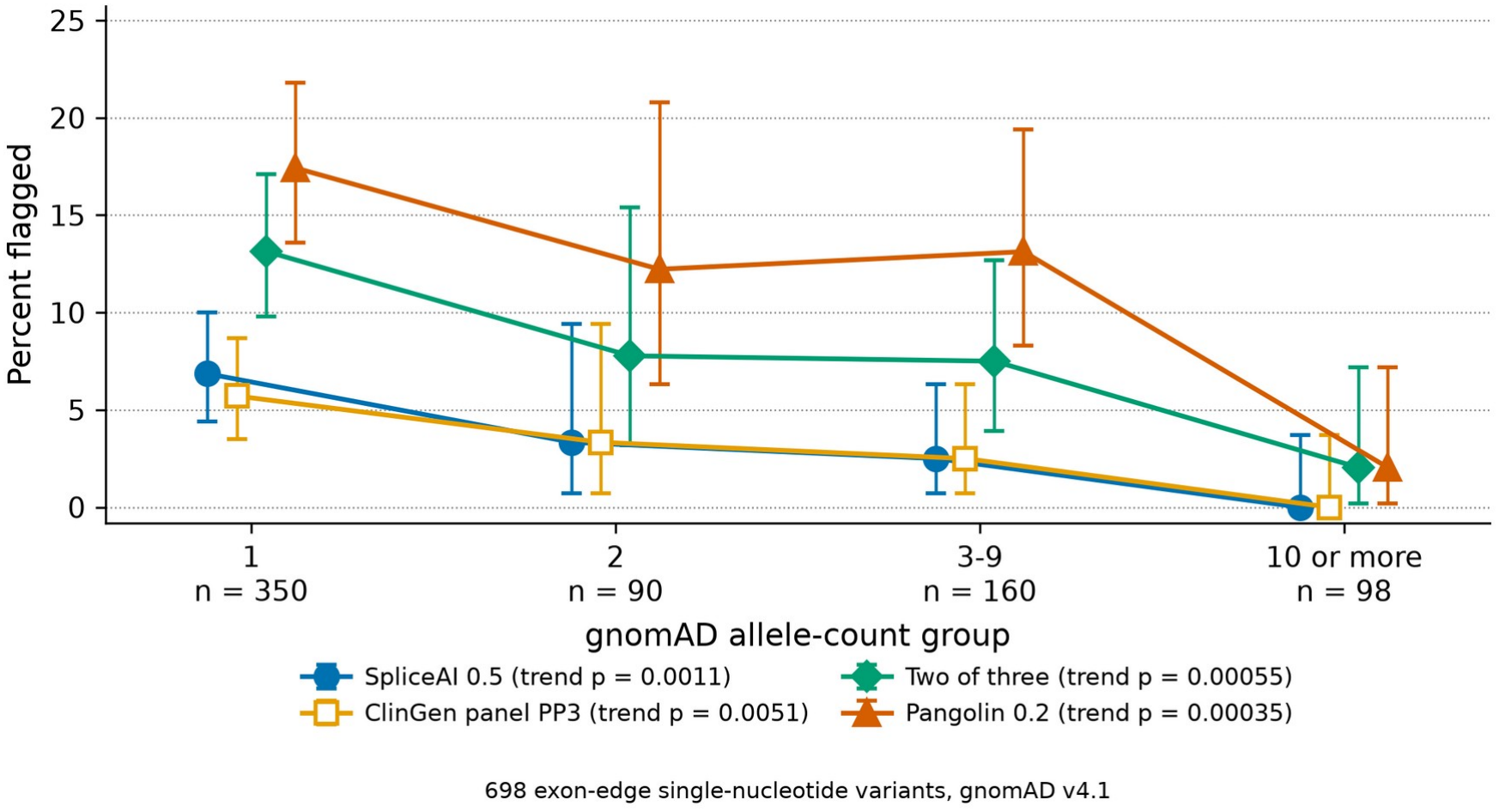
Splicing flags concentrate in the rarest exon-edge variants in gnomAD. Percentage of exon-edge single-nucleotide variants in gnomAD v4.1 (n = 698; passing quality filters and not classified pathogenic in ClinVar) flagged by each rule, by allele count. Whiskers are exact 95% binomial intervals; p values are from the Cochran-Armitage test for trend. Selection keeps disease alleles rare, so flags among the rarest variants include some real splicing defects; the 98 variants seen ten or more times give the closest available estimate of false alarms. Post hoc, descriptive analysis.

### Missense and protein predictors

On the 68 laboratory-tested missense variants, AlphaMissense at 0.564 flagged 43 of 47 with lost function and passed 10 of 21 with function kept; the pre-specified series rule (exploratory, as these variants had been examined before) flagged 42 and passed 15. REVEL at the panel’s cut-offs gave PP3 to 43 of 47 with lost function (no code for 4) and, among the 21 with function kept, PP3 to 7, BP4 to 5 and no code to 9. Areas under the curve on this set: REVEL 0.885, AlphaMissense 0.811, FoldX 0.68, ThermoMPNN 0.64. On the unseen ClinVar missense test (217 pathogenic, 38 benign), AlphaMissense flagged 207 and passed 31; the series rule flagged 181 and passed 33, failing its pass mark of keeping at least 90% of pathogenic calls (McNemar 2 against 26). REVEL gave PP3 to 159 pathogenic variants (no code 54, BP4 4) and BP4 to 30 benign (no code 6, PP3 2). Areas under the curve on this set: REVEL 0.964, AlphaMissense 0.949, FoldX 0.80, ThermoMPNN 0.80; ClinVar classifications may themselves have used REVEL. FoldX binding energy flagged 13 of 33 interface variants with lost function and none of 7 with function kept. Repeating whole-chain FoldX three times changed no call at 1.6 kcal/mol (30 of 65 damaging either way), although the standard deviation across the three runs reached 1.9 kcal/mol for one variant (median 0.07).

### Real VUS followed over time

Of 3,012 NF1 single-letter VUS in ClinVar in January 2022, 2,870 (95%) were still unresolved in November 2026; of 4,394 in January 2024, 4,282 (97%) were. After excluding variants used to choose rules, 125 and 108 had been resolved. Today’s panel codes would have pointed the wrong way for 1 of 125 and 2 of 108 (Figure 4, Table 3).

**Table 3.** Direction of today’s ClinGen NF1 panel codes for ClinVar VUS that were later resolved.

| Window | Later pathogenic (n) | PP3 or PVS1 | No code | BP4 | Later benign (n) | BP4 | No code | PP3 |
|---|---|---|---|---|---|---|---|---|
| January 2022 | 58 | 45 | 12 | 1 | 67 | 59 | 8 | 0 |
| January 2024 | 21 | 19 | 1 | 1 | 87 | 80 | 6 | 1 |

**Figure 4.**
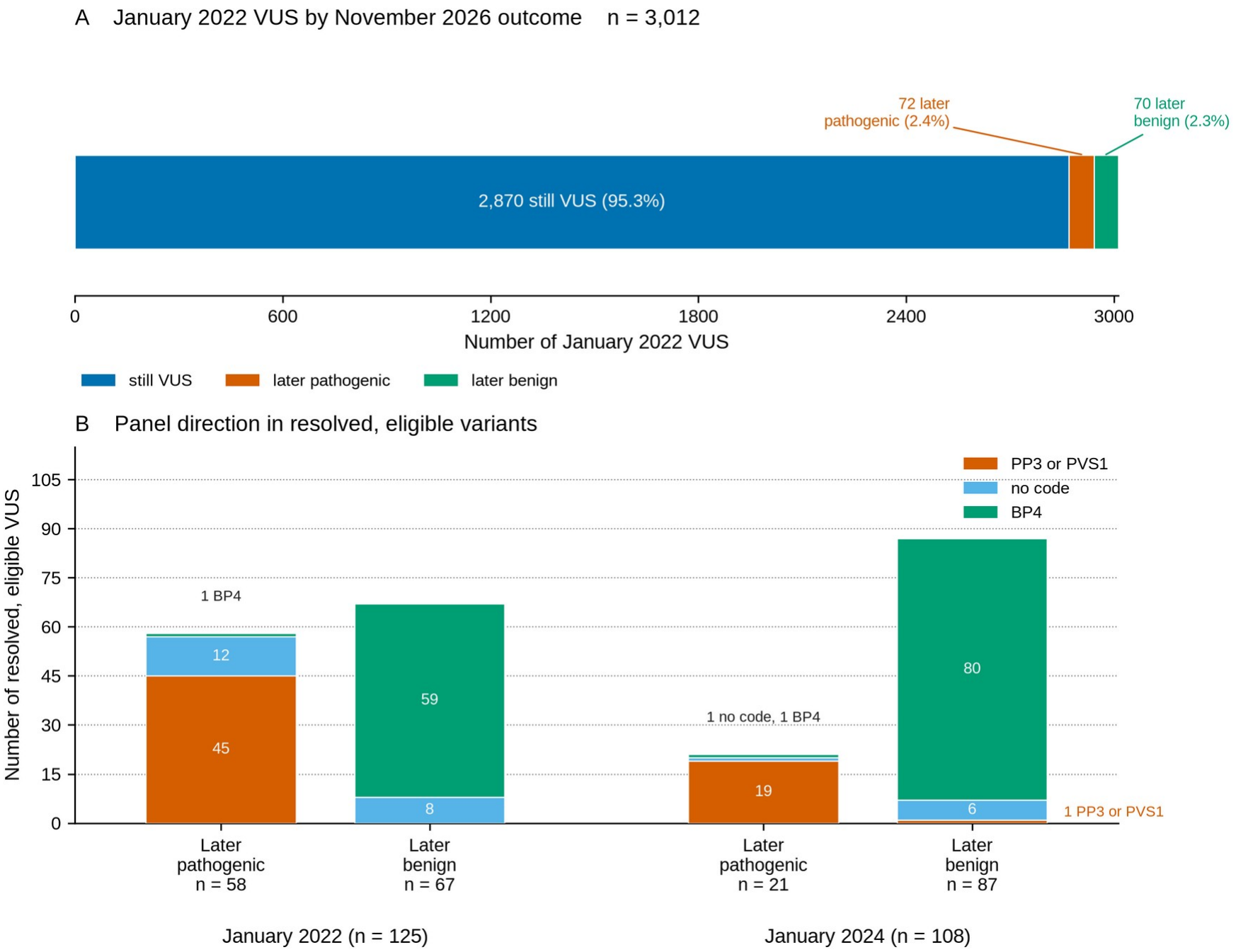
What happened to NF1 variants of uncertain significance. (A) November 2026 outcome of 3,012 NF1 single-nucleotide variants classed as uncertain significance in ClinVar in January 2022: 2,870 (95.3%) unresolved (still VUS, conflicting or other; shown as “still VUS”), 72 later pathogenic or likely pathogenic, and 70 later benign or likely benign. (B) Direction of today’s ClinGen NF1 panel codes for resolved variants, excluding variants used to choose rules (January 2022, n = 125; January 2024, n = 108): PP3 or PVS1 (pathogenic direction), no code, or BP4 (benign direction).

The wrong-way codes were c.3436G>C p.Val1146Leu (now likely pathogenic), c.-273A>G in the 5’ untranslated region (now pathogenic) and c.1260+13G>C (now benign or likely benign), names as printed by ClinVar on NM_001042492.3. Every exon-edge variant that later became pathogenic without a splicing PP3 was flagged by Pangolin (5 of 5 and 1 of 1); among exon-edge variants that later became benign, Pangolin flagged 1 of 22 and 0 of 17.

Restricting to outcomes reviewed by an expert panel or multiple submitters gave the same directions.

### Reproducibility

The independent re-run gave identical SpliceAI, Pangolin and AlphaGenome scores for all 388 answer-key variants (and MaxEntScan scores for the 117 it can score), and all 48,460 ThermoMPNN values within 0.0001. Single whole-chain FoldX runs differed by a median of 0.04 kcal/mol but by up to 2.07 kcal/mol, changing no call at 1.6 kcal/mol; this led to the three-run repeat. The independent gnomAD analysis gave identical SpliceAI and Pangolin scores for all 345 shared variants; its three extra variants reflected an exclusion that the gnomAD plan did not state, and its counts are reported as primary. The independent SpliceVarDB analysis found that this study’s first build had missed deletions listed by name in earlier answer keys; the corrected counts are those reported. The independent REVEL join matched ours for all 68 laboratory variants.

## Discussion

The central finding is consistent across every kind of truth we could assemble, although RNA-normal exon-edge variants were too few to measure false alarms directly. At NF1 exon edges, SpliceAI’s genome-wide threshold, and the ClinGen panel’s stricter splicing rule, leave a meaningful share of splicing defects without a pathogenic code. Pangolin catches most of them, on RNA from laboratories that played no part in choosing the rule and on real VUS that were later resolved. Its cost is measurable: Pangolin flagged about one in ten exon-edge variants seen in two or more gnomAD individuals, against one in fifty for SpliceAI, but none of the 15 most common, only 2% of those seen ten or more times, and no RNA-normal variant beyond those SpliceAI also flagged. Flags from every rule concentrated in the rarest variants, as expected if some of them are real defects.

That profile suits a flag rather than an evidence code. A splicing code adds points toward pathogenicity, and a one-in-ten false-alarm rate in population variants is too high for that. A flag only sends the variant for RNA testing, by exon trap or patient RNA, whose result then enters the classification through the panel’s RNA codes. Requiring two of three predictors to agree is the more conservative alternative, with fewer catches and fewer flags.

For missense variants, REVEL, the panel’s chosen tool, had a higher area under the curve than AlphaMissense on laboratory truth (n = 68; not formally compared), and AlphaMissense at 0.564 flagged 11 of 21 variants whose function was kept. Adding stability and structure to AlphaMissense looked better on the laboratory set but failed on unseen data. These measures carry real signal but mostly repeat what sequence-based predictors already capture. We recommend reporting them as mechanistic context for a clinician, not as votes, and running whole-chain FoldX at least three times.

The VUS follow-up shows where the real bottleneck lies. Nearly five years on, 95% of January 2022 NF1 VUS were still unresolved. For those resolved, today’s codes rarely pointed the wrong way, but 12 of 58 later-pathogenic variants would have had no code at all. Among these resolved variants, a selected and easier subset, the limit was more often missing evidence than mistaken prediction. A practical tool should rank each VUS by the single test most likely to resolve it: RNA for a flagged exon-edge variant, parental testing for a possible de novo variant, or a structured phenotype.

The broader point is methodological. Each rare disease has its own architecture, and its interpretation tool should be tested against its own RNA, laboratory and population truth, with rules fixed in advance. An independent re-run by a second AI agent was part of the method, and it caught errors that self-checking had missed, including deletions missed by an exclusion step, an exclusion applied but not written in a plan, and a misattributed citation. NF1 is the worked example; SPRED1, TSC1 and TSC2 are natural next genes.

## Limitations

- RNA-normal exon-edge variants remain few (12 after pooling every source), so false alarms rest mainly on gnomAD stand-ins. Those are upper bounds, since a genotype-first study of more than one million people found NF1 pathogenic variants in 1 in 1,286, half of them in people without clinical features of NF1 and many of them mosaic (Safonov et al. 2025) [31].
- ClinVar labels and later VUS resolutions may themselves have used SpliceAI or REVEL, which favours those tools.
- The panel’s cut-offs were applied after the primary analyses, to existing scores; the ClinVar test stored only the maximum SpliceAI score, so its gain-and-loss arm could not be checked there.
- The laboratory missense set is small, and the panel does not use PS3, so laboratory assays carry no points under its rules.
- Splicing effects inside exons were often missed by every tool. Prime editing with an RNA readout in endogenous NF1 exons offers a route to truth for these variants [32].
- Resolved VUS are the easier cases; the unresolved majority cannot be scored against truth.

## Conclusions

For NF1, the ClinGen panel’s codes are a sound base, but at exon edges they leave a substantial share of splicing defects without a pathogenic code. Pangolin at exon edges recovers most of them, at a false-alarm cost that is small among common variants and concentrated among the rarest. We recommend it as a trigger for RNA testing rather than as evidence; the tool is for research use and has not been validated for clinical classification. REVEL did at least as well as AlphaMissense and is the panel’s missense code, and protein stability and structure are context. Most NF1 VUS stay unresolved for years, so the next tool should rank each VUS by the test most likely to resolve it. The method, testing against the gene’s own truth with rules fixed in advance and an independent re-run, can be applied to other genes.

## List of abbreviations

ACMG/AMP: American College of Medical Genetics and Genomics / Association for Molecular Pathology
BP4, BP7, PM1, PM2, PP3, PS3, PVS1: ACMG/AMP evidence codes
ClinGen: Clinical Genome Resource
CSpec: ClinGen Criteria Specification Registry
gnomAD: Genome Aggregation Database
MANE: Matched Annotation from NCBI and EMBL-EBI
REVEL: Rare Exome Variant Ensemble Learner
RT-PCR: reverse transcription polymerase chain reaction
VUS: variant of uncertain significance

## Declarations

### Ethics approval and consent to participate

Not applicable. The study used only published, de-identified, variant-level data from public databases and the literature. It involved no human participants, samples or identifiable information, and therefore was not human subjects research requiring institutional review board approval.

### Consent for publication

Not applicable.

### Availability of data and materials

The tool and the study code (tool version 0.3.0, released on GitHub as v0.3.1; Apache 2.0 licence), the written plans with their dated change logs, the results files, and Pangolin scores for all 4,536 possible single-nucleotide changes at NF1 exon edges are available at https://github.com/prabhupatil16/nf1-variant-interpretation and archived as release v0.3.1 at Zenodo (doi:10.5281/zenodo.24912922) [33]. Version 0.3.0 applies the ClinGen NF1 panel’s codes and flags exon-edge variants with Pangolin of 0.2 or more and no splicing PP3 for RNA testing; it can be used as a web page with nothing to install. Per-variant tables that contain SpliceAI scores or licensed source data are not redistributed; the code regenerates them from public sources. Source data are public: ClinVar, gnomAD v4.1, SpliceVarDB (CC BY-NC), REVEL v1.3, the protein structures 7PGR, 6OB2 and 6V65 in the Protein Data Bank, and the cited RNA studies.

### Authors’ contributions

PP is the sole author. PP conceived and designed the study, built the variant-interpretation tool, wrote the pre-specified plans and pass marks, directed and reviewed every analysis, interpreted the results and wrote the manuscript. Use of large language models is described in Methods. The author read and approved the final manuscript.

## Acknowledgements

Not applicable.

